# Restore Intestinal Vitamin D Receptor to Slow Down Progression of Amyotrophic Lateral Sclerosis

**DOI:** 10.64898/2026.12.11.773342

**Authors:** Yongguo Zhang, QinLi Jiang, Erykah Walton, Yinglin Xia, Jun Sun

**Author notes:** Corresponding author: Jun Sun, Ph.D., AAAS Fellow, AGAF, FAPS, Professor.

## Abstract

Amyotrophic lateral sclerosis (ALS) is a progressive neurodegenerative disease. Vitamin D deficiency is associated with a higher risk of ALS. Vitamin D/vitamin D receptor (VDR) play critical roles in regulating microbiome, barrier function, and innate immunity. However, the role of intestinal VDR in the development of ALS is unknown. Here, we test our hypothesis that enhancing intestinal epithelial VDR might contribute to delayed ALS progression. SOD1^G93A^ and TDP43 mice were used to test intestinal VDR expression during ALS progression via Western blots (WB), real-time PCR, and IHC staining. We then treated mice with sodium butyrate or probiotics, known for their therapeutic roles in intestinal inflammation and dysbiosis, to investigate the correlation of intestinal VDR with ALS progression. Before ALS onset, 2-month-old SOD1^G93A^ mice already had significantly lower expression of intestinal VDR. At the molecular level, VDR target gene *Claudin-5* and lysosome were reduced in SOD1^G93A^ mice. At 4-month-old mice, a late stage of ALS, intestinal VDR, Claudin-5, and Lysosome were further decreased. SOD1^G93A^ mice with butyrate treatment showed increased intestinal epithelial VDR. The TDP43 mice also had significantly lower intestinal VDR, Claudin-5, and lysosome. TDP43 mice with butyrate or probiotic VSL#3 treatment showed increased the expression of intestinal VDR, Claudin-5, and lysosome. The enhanced VDR was correlated with longer rotarod test time, indicating enhanced muscle function. We have demonstrated a novel link between intestinal VDR and ALS progression. Our study provides a potential therapeutic strategy and mechanism by enhancing VDR expression to treat ALS through a gut-microbiome-neuron axis.

**Graphical:** 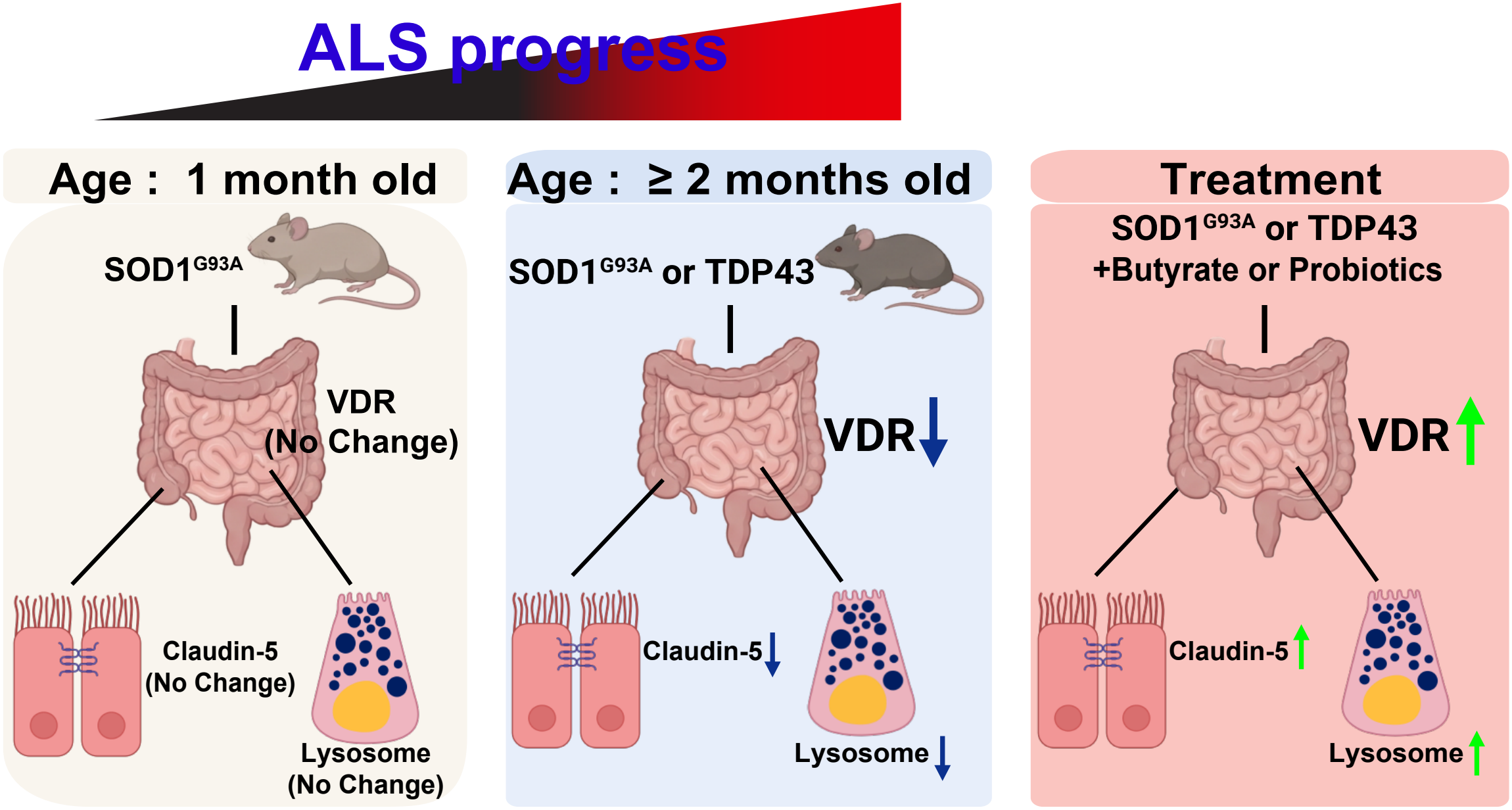

## Introduction

ALS has progressive motor neuron death and skeletal muscle atrophy and paralysis ^1–4^. Most patients with ALS die within 5 years of disease onset. The lifetime risk of ALS is about 1 in 472 in women and 1 in 350 in men ^5, 6^. The Department of Veterans Affairs has recognized ALS as a service-connected disease because Veterans have twice higher risk of developing ALS than the general population ^7^. A 2026 paper^8^ further demonstrates that service in the Air Force and Coast Guard was associated with higher rates of ALS and service in the Marines a lower rate. Officers had higher rates than enlisted personnel, indicating that the exposure to military environments increases risk of ALS ^8^. Despite intensive research efforts, there is no effective cure for ALS ^7, 9, 10^. Our previous work has demonstrated gut dysbiosis, damaged barriers, and intestinal inflammation in ALS. Bacterial metabolites or probiotics can recover intestinal barrier and clean protein aggregation to delay disease progression in ALS SOD1^G93A^ and TDP43 mouse models ^11–16^.

Vitamin D is an environmental factor important for bone health, immune function, and muscle strength. Low levels of vitamin D have been associated with a higher risk of ALS ^17–19^. Vitamin D is the only vitamin that is not mainly synthesized by bacteria and its production depends on diets and exposure to sunlight. Recent studies have demonstrated the novel roles of Vitamin D/Vitamin D receptor (VDR) in shaping microbiome ^20^ and innate immunity ^21^. VDR mediates most known functions of active form of vitamin D, 1,25-dihydroxyvitamin D (1,25(OH)_2_D_3_),. Once VDR binds with 1,25(OH)_2_D_3_, VDR heterodimerizes with the retinoid X receptor (RXR) in nuclei. Activated VDR then binds to the vitamin D-response element (VDRE) in the target gene promoter to regulate gene transcription ^22^. VDR’s target genes include genes for the antimicrobial peptide (AMP) cathelicidin precursor ^23^, β-defensin^24^, autophagy regulator ATG16L1^21^, proliferation regulator Axin1^25^ and tight junction proteins Claudin-2 and 5 ^26^. Early laboratory studies showing that 1,25D induces macrophages and monocytes to produce endogenous antimicrobial cathelicidin LL-37 ^23^. Thus, mechanisms of vitamin D/VDR-innate immune signaling through producing cytokines and AMPs, shaping microbiome, modulating barrier functions ^27–30^ ^26, 31, 32^. In addition to the effort in the previous studies ^27^, we also recognize the role of vitamin D/VDR signaling in the gut-brain-microbiota ^33^.

Here, we test our hypothesis that enhancing intestinal VDR might contribute to delayed ALS progression. SOD1^G93A^ and TDP43 mice were used to test intestinal VDR expression during ALS progression via WB, real-time PCR, and IHC staining. We then treated mice with sodium butyrate, or probiotics to investigate the correlation of intestinal VDR with ALS progression. Better understand the role of intestinal VDR in ALS might provide a new mechanism by targeting VDR expression with microbial metabolites or probiotics to slow down ALS through a gut-microbiome-neuron axis.

## Results

### Decreased intestinal expression VDR in the SOD1^G93A^ mice with ALS symptoms

First, we used the SOD1^G93A^ mice to examine VDR mRNA levels in intestine via RT-PCR. In colon sections, SOD1^G93A^ mice at 4-month-old had significantly lower intestinal VDR mRNA expression compared with age-matched wild-type (WT) mice via RT-PCR (**Figure 1A**). Then we checked VDR protein levels in colons and found that SOD1^G93A^ mice had a lower VDR level, compared with those in the age-matched WT mice by Western blots (WB) (**Figure 1B)** and IHC staining (**Figure 1C**).

**Figure 1.**
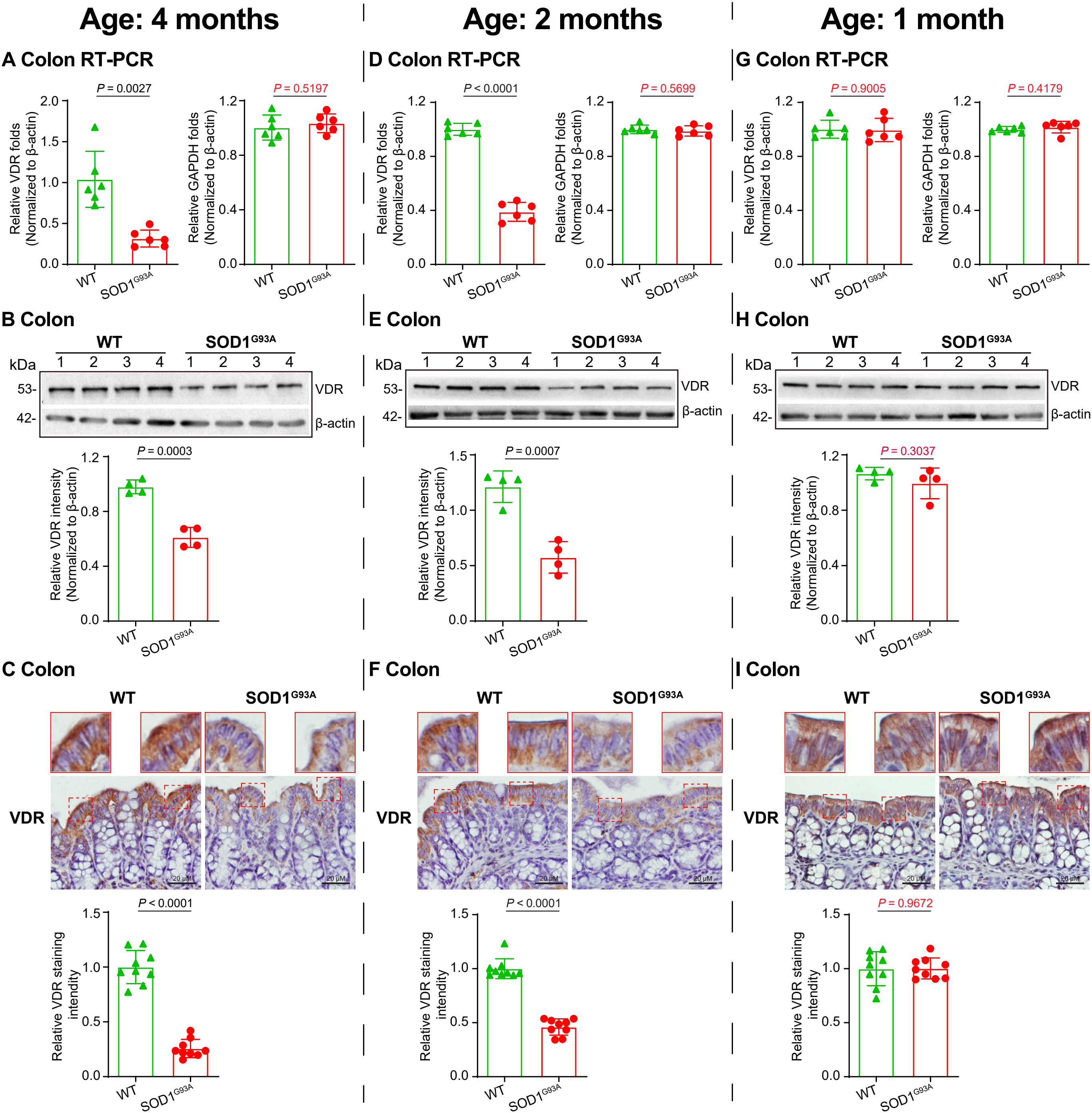
Decreased intestinal VDR in the SOD1^G93A^ mice with ALS symptoms. **(A)** At 4-month old, a late stage of ALS, SOD1^G93A^ mice had significantly lower VDR mRNA level, compared with age-matched WT mice via RT-PCR in colon. Data are expressed as mean ± SD and statistically compared using Welch’s t-test with *P*-value indicated (n = 6). **(B)** At 4-month old, intestinal VDR expression was decreased in SOD1^G93A^ mice compared with age-matched WT mice via Western blots (WB). Data are expressed as mean ± SD and statistically compared using Welch’s t-test with *P*-value indicated (n = 4). **(C)** Intestinal VDR was down-regulated in 4-month-old SOD1^G93A^ mice, compared with age-matched WT mice. The relative IHC staining intensity was quantified by counting three images for each sample using ImageJ. Data are expressed as mean ± SD and statistically compared using Welch’s t-test with *P*-value indicated (n = 9). **(D)** At 2-month old, before ALS onset, SOD1^G93A^ mice had significantly lower intestinal VDR mRNA level compared with age-matched WT mice via RT-PCR in colon. Data are expressed as mean ± SD and statistically compared using Welch’s t-test with *P*-value indicated (n = 6). **(E)** At 2-month old, SOD1^G93A^ mice had significantly lower intestinal VDR expression, compared with age-matched WT mice via WB. Data are expressed as mean ± SD and statistically compared using Welch’s t-test with *P*-value indicated (n = 4). **(F)** Intestinal VDR expression was down-regulated in 2-month old SOD1^G93A^ mice, compared with age-matched WT mice by IHC staining. Data are expressed as mean ± SD and statistically compared using Welch’s t-test with *P*-value indicated (n = 9). **(G)** At 1-month old, SOD1^G93A^ mice had no change of VDR mRNA level in colon in SOD1^G93A^ mice compared with age-matched WT mice via RT-PCR. Data are expressed as mean ± SD and statistically compared using Welch’s t-test with *P*-value indicated (n = 6). **(H)** At 1 month old, the protein expression level of VDR was not changed in SOD1^G93A^ mice, compared with age-matched WT mice via WB. Data are expressed as mean ± SD and statistically compared using Welch’s t-test with *P*-value indicated (n = 4). **(I)** At 1 month old, intestinal VDR expression was not changed in SOD1^G93A^ mice model compared with age-matched WT mice, as determined by IHC staining. Data are expressed as mean ± SD and statistically compared using Welch’s t-test with *P*-value indicated (n = 9).

### Reduced intestinal VDR in the SOD1^G93A^ mice started at 2 months old

We further investigated the levels of VDR at the different stages of ALS. Before ALS onset, SOD1^G93A^ mice (2-month-old) had significantly lower expression of intestinal VDR, compared with age-matched WT mice via RT-PCR, Western blots (WB), and IHC staining (**Figure 1D-1F**). We found no change of VDR at the mRNA and protein levels in 1-month-old SOD1^G93A^ mice, compared with 1-month-old WT mice (**Figure 1G-1I**).

### Reduced VDR target gene Claudin-5 during the progression of ALS

*Claudin-5* is a downstream target gene of the VDR, that helps maintain barrier integrity through tight junctions ^26^. Lack of VDR led to decreased Claudin-5 expression and increased susceptibility to inflammation ^26, 31, 32^. At 4-month-old, SOD1^G93A^ mice had reduced Claudin-5 and unchanged Claudin-7 in colon (**Figure 2A**). At 2-month-old, SOD1^G93A^ mice had significantly lower expression of Claudin-5, compared with WT mice (**Figure 2B**). At one-month old, Claudin-5 was not changed in SOD1^G93A^ mice (**Figure 2C**).

**Figure 2.**
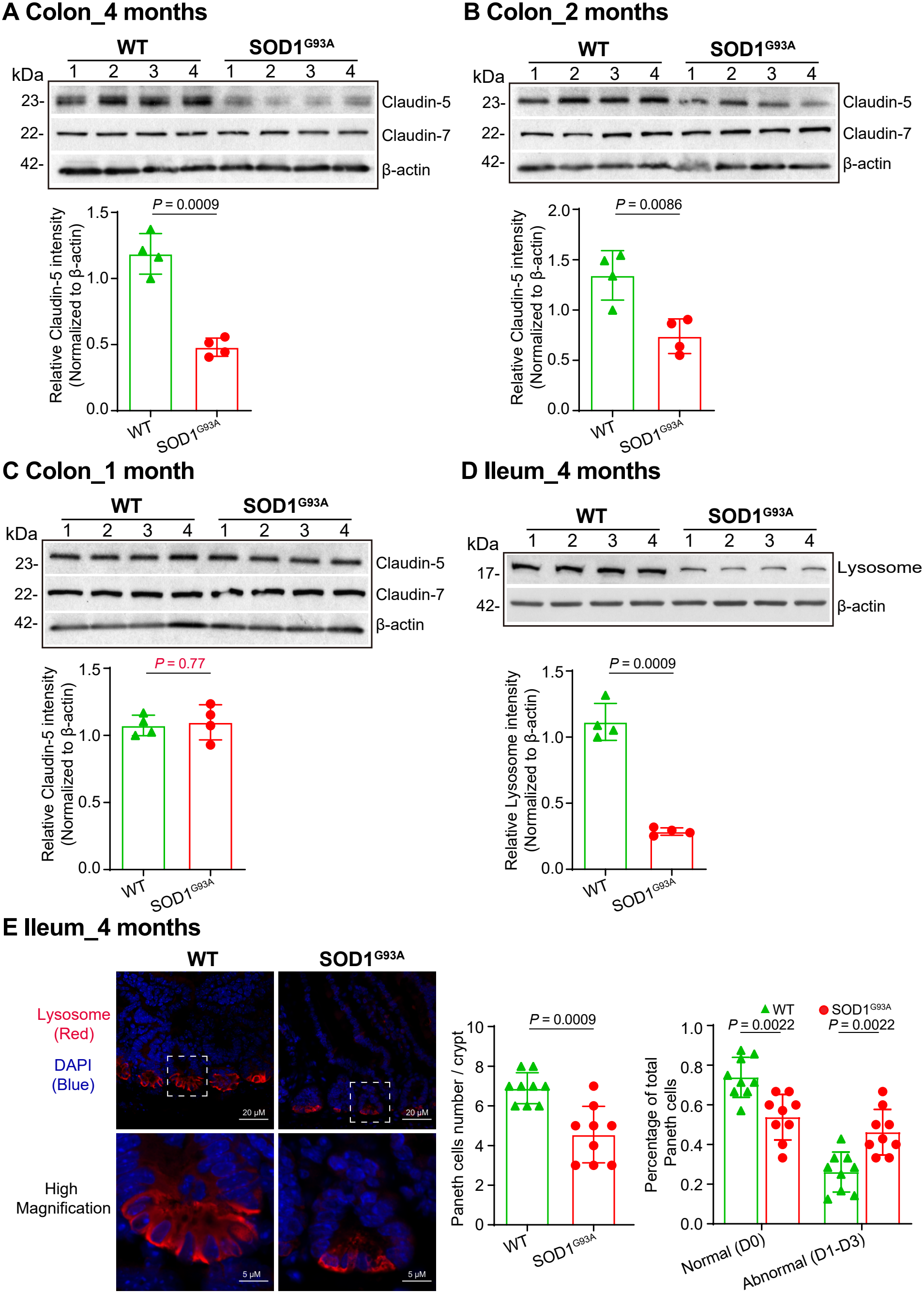
Reduced Claudin-5 and Lysosome during the progression of ALS. **(A)** At 4-month old, SOD1^G93A^ mice had decreased VDR target gene Claudin-5 and unchanged Claudin-7 in colon, compared with age-matched WT mice via WB. Data are expressed as mean ± SD and statistically compared using Welch’s *t*-test with *P*-value indicated (n = 4). **(B)** At 2-month old, SOD1^G93A^ mice had significantly lower expression of Claudin-5 and unchanged Claudin-7 expression compared with age-matched WT mice via WB. Data are expressed as mean ± SD and statistically compared using Welch’s *t*-test with *P*-value indicated (n = 4). **(C)** At 1 month old, Claudin-5 was not changed in SOD1^G93A^ mice. Data are expressed as mean ± SD and statistically compared using Welch’s *t*-test with *P*-value indicated (n = 4). **(D)** In ileum, Lysozyme was lower in SOD1^G93A^ aged 4-month-old, compared to age-matched WT mice in WB. Data are expressed as mean ± SD and compared statistically using Welch’s *t*-test with *P*-value indicated (n = 4). **(E)** Lysosome IF staining data showed decreased Paneth cell number per crypt in SOD1^G93A^. The percentage of normal Paneth cells was lower in contrast to higher percentage of abnormal Paneth cells in SOD1^G93A^ aged 4-months old, compared to age-matched WT mice. The Paneth cells were quantified by counting three crypts for each sample. Data are expressed as mean ± SD and statistically compared using Welch’s *t-*test with *P*-value indicated (n = 9). Paneth cells displayed normal (D0) and abnormal (D1-D3) patterns of lysozyme ^21, 35^. The normal / abnormal Paneth cells was quantified by counting three crypts for each sample. Data are expressed as mean ± SD and compared statistically using two-way ANOVA test with *P*-value indicated (n = 9).

Abnormalities of Paneth cell in the small intestine trigger inflammation by disrupting secretory and antimicrobial functions. VDR affects multiple downstream events within Paneth cells that inhibit intestinal inflammation and infection ^34, 35^. In ileum, Lysozyme was decreased in 4-month-old SOD1^G93A^, compared to age-matched WT mice (**Figure 2D**). IF staining data of Lysosome also showed decreased Paneth cells per crypt in SOD1^G93A^ mice, compared to WT mice. The percentage of normal Paneth cells was lower in contrast to higher percentage of abnormal Paneth cells in 4-month-old SOD1^G93A^ mice (**Figure 2E**).

### Reduced intestinal VDR in the TDP43 mice

We then investigated another ALS mice model TDP43 mice ^36–38^ for the level of intestinal VDR during the disease progression. At three-month-old, TDP43 mice had significantly lower VDR mRNA expression in colon, compared with age-matched WT mice (**Figure 3A**). Intestinal protein levels of VDR and Claudin-5 were decreased, whereas Claudin-7 expression was not changed in TDP43 mice (**Figure 3B**). By IHC staining, we further confirmed that intestinal VDR expression was down-regulated in TDP43 mice model, compared with WT mice (**Figure 3C**).

**Figure 3.**
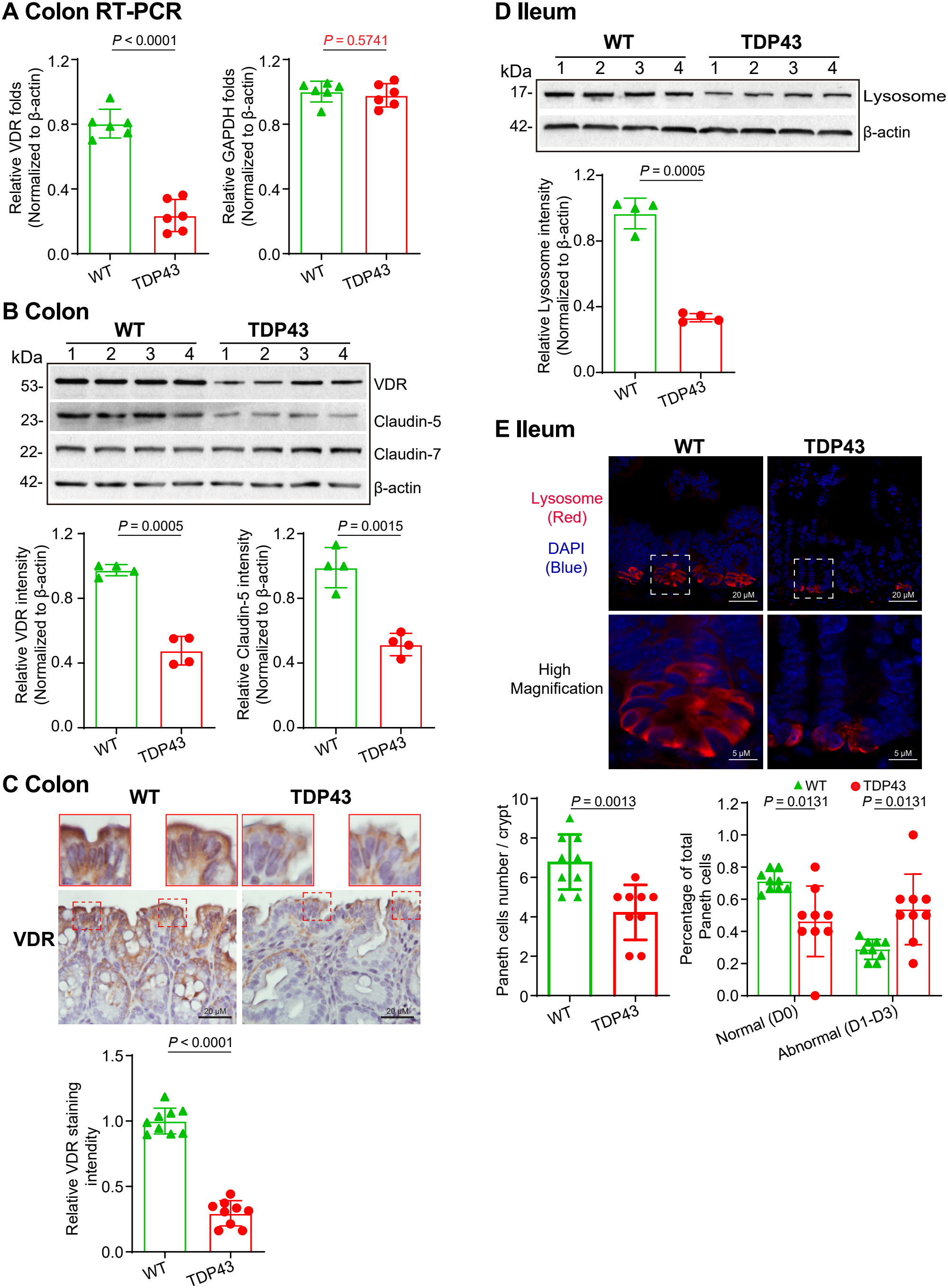
TDP43 mice had significantly reduced intestinal VDR and VDR-related proteins. **(A)** At 3-month-old, TDP43 mice had significantly lower intestinal VDR mRNA expression in colon compared with age-matched WT mice. Data are expressed as mean ± SD and statistically compared using Welch’s *t*-test with *P*-value indicated (n = 6). **(B)** Intestinal VDR and Claudin-5 expression were decreased in TDP43 mice. Data are expressed as mean ± SD, n = 4 and statistically compared using Welch’s *t*-test with *P*-value indicated. **(C)** Intestinal VDR was down-regulated in TDP43 mice. The relative IHC staining intensity was quantified by counting three images for each sample using ImageJ. Data are expressed as mean ± SD and statistically compared using Welch’s *t*-test with *P*-value indicated (n = 9). **(D)** TDP43 mice had decreased Lysozyme, compared to age-matched WT mice. Data are expressed as mean ± SD and compared statistically using Welch’s *t*-test with *P*-value indicated (n = 4). **(E)** TDP43 mice showed decreased Paneth cell number per crypt in Lysosome. Data are expressed as mean ± SD and statistically compared using Welch’s *t-*test with *P*-value indicated (n = 9). TDP43 mice aged 3 months had lower percentage of normal Paneth cells and higher percentage of abnormal Paneth cells, compared to age-matched WT mice. Data are expressed as mean ± SD and compared statistically using two-way ANOVA test with *P*-value indicated with *p*-value indicated (n = 9).

The Lysozyme was lower in TDP43 aged three-month-old, compared to age-matched WT mice (**Figure 3D**). IF staining of Lysosome showed decreased Paneth cell number / crypt in TDP43 mice, compared to WT mice. The percentage of normal Paneth cells was lower in contrast to higher percentage of abnormal Paneth cells in TDP43 mice, compared to WT mice (**Figure 3E**).

### SOD1^G93A^ mice with butyrate treatment showed a significantly increased intestinal VDR and related proteins expression

It is known that SOD1^G93A^ mice treated with 2% butyrate showed longer life span ^12, 14–16^. In SOD1^G93A^ mice with butyrate treatment, VDR mRNA level was significantly increased, compared with SOD1^G93A^ mice without treatment (**Figure 4A**). Butyrate treatment also significantly increased intestinal VDR and Claudin-5, whereas Claudin-7 expression was not changed (**Figure 4B**). We further confirmed that enhanced VDR expression in the colon of SOD1^G93A^ mice with butyrate treatment by IHC (**Figure 4C**). Butyrate treatment significantly restored Lysosome in SOD1^G93A^ mice (**Figure 4D**). Butyrate treatment significantly increased the number of Paneth cell / crypt in SOD1^G93A^ mice with. The percentage of normal Paneth cells was significantly increased, whereas percentage of abnormal Paneth cells was significantly decreased in SOD1^G93A^ mice with butyrate treatment, compared with SOD1^G93A^ mice without treatment (**Figure 4E**). Increased VDR level was correlated with increased rotarod time shown in **Figure 4F**. The changes of enhanced intestinal VDR expression levels were correlated with slower ALS disease progression.

**Figure 4.**
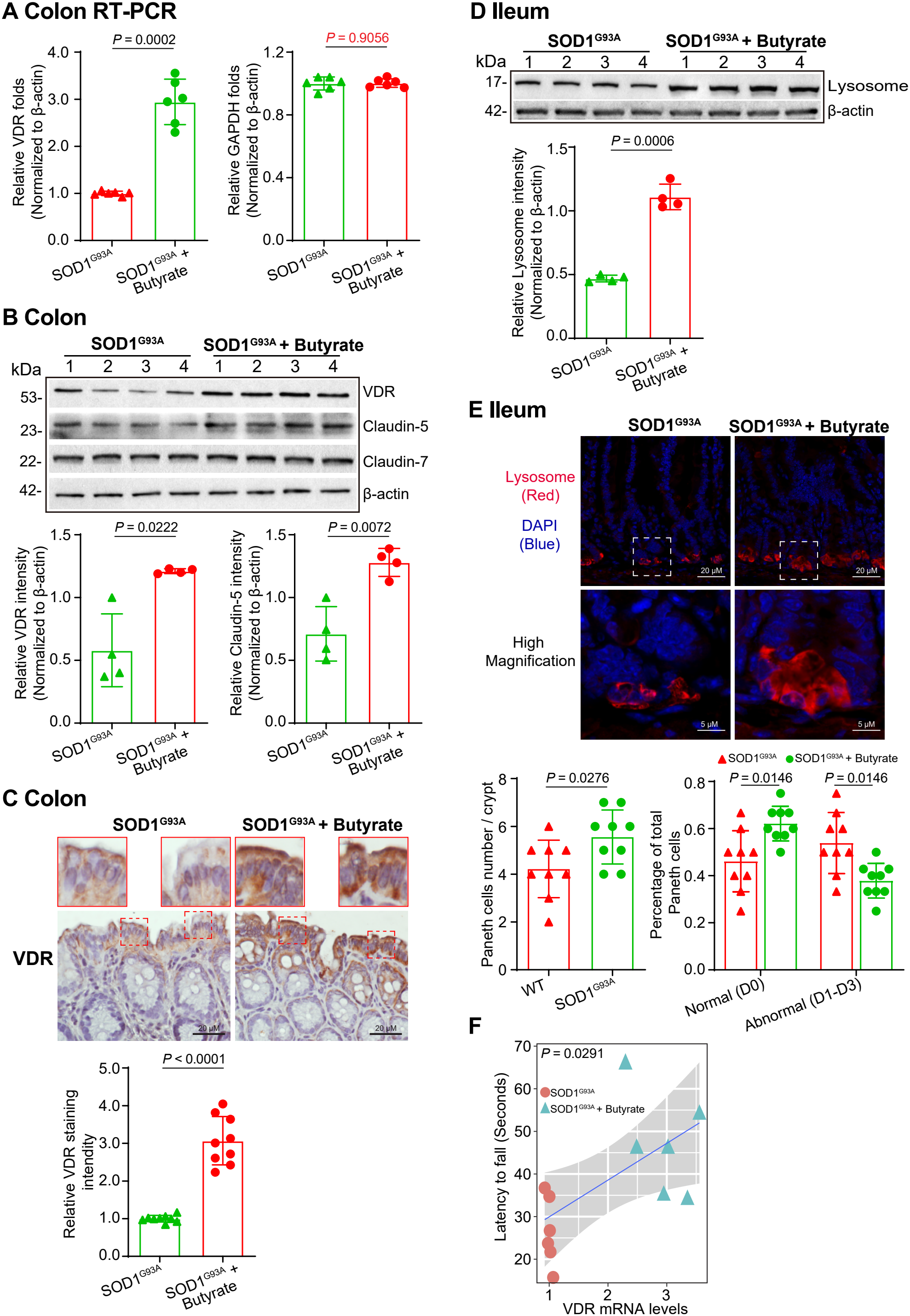
SOD1^G93A^ mice with butyrate treatment showed a significantly increased intestinal VDR and related proteins. **(A)** In colon, VDR mRNA level was significantly increased in SOD1^G93A^ mice with butyrate treatment, compared with SOD1^G93A^ mice without treatment via RT-PCR. SOD1^G93A^ mice were treated with 2% butyrate in the drinking water from the age of 9 to 16 weeks. Data are expressed as mean ± SD and statistically compared using Welch’s *t*-test with *P*-value indicated (n = 6). **(B)** SOD1^G93A^ mice with butyrate treatment showed a significantly increased VDR and Claudin-5, compared with SOD1^G93A^ mice without treatment. Data ae expressed as mean ± SD, n = 4 and statistically compared using Welch’s *t*-test with *P*-value indicated. **(C)** Enhanced VDR expression in intestinal SOD1^G93A^ mice with butyrate treatment. The relative IHC staining intensity was quantified using ImageJ with counting three images for each sample. Data are expressed as mean ± SD, n = 9 and statistically compared using Welch’s *t*-test with *P*-value indicated. **(D)** In ileum, butyrate treatment significantly restored Lysosome in SOD1^G93A^ mice compared with SOD1^G93A^ mice without treatment via WB. Data are expressed as mean ± SD, n = 4 and compared statistically using Welch’s *t*-test with *P*-value indicated. **(E)** Number of Paneth cell / crypt was significantly increased in SOD1^G93A^ mice with butyrate treatment compared with SOD1^G93A^ mice without treatment via lysosome IF staining. Data are expressed as mean ± SD, n = 9 and statistically compared using Welch’s *t-*test with *P*-value indicated. The percentage of abnormal Paneth cells was significantly decreased in SOD1^G93A^ mice with butyrate treatment compared with SOD1^G93A^ mice without treatment via lysosome IF staining. Data are expressed as mean ± SD, n = 9 and compared statistically using two-way ANOVA test with *P*-value indicated. **(F)** Increased VDR mRNA expression levels were correlated with increased rotarod time in SOD1^G93A^ mice treated with butyrate. A regression analysis of VDR mRNA expression levels against rotarod time was performed and a scatter plot was generated with a regression line. The *P*-value in the plot indicates the significance level of Spearman correlation coefficient. n = 6 and the statistical analyses and scatter plot were performed using R software.

### Butyrate treatment restored VDR in the intestine of TDP43 mice

TDP43 mice with butyrate treatment had significantly increased VDR mRNA level compared with TDP43 mice without treatment in colon (**Figure 5A**). TDP43 mice with butyrate treatment showed a significantly increased intestinal VDR and Claudin-5, compared with TDP43 mice without treatment (**Figure 5B**). Furthermore, TDP43 mice treated with butyrate had increased VDR, as determined by IHC (**Figure 5C**). In ileum, TDP43 mice with butyrate treatment significantly restored Lysosome, compared with TDP43 mice without treatment (**Figure 5D**). Butyrate treatment significantly increased total number of Paneth cells and the percentage of normal Paneth cells, and significantly decreased abnormal Paneth cells (**Figure 5E**).

**Figure 5.**
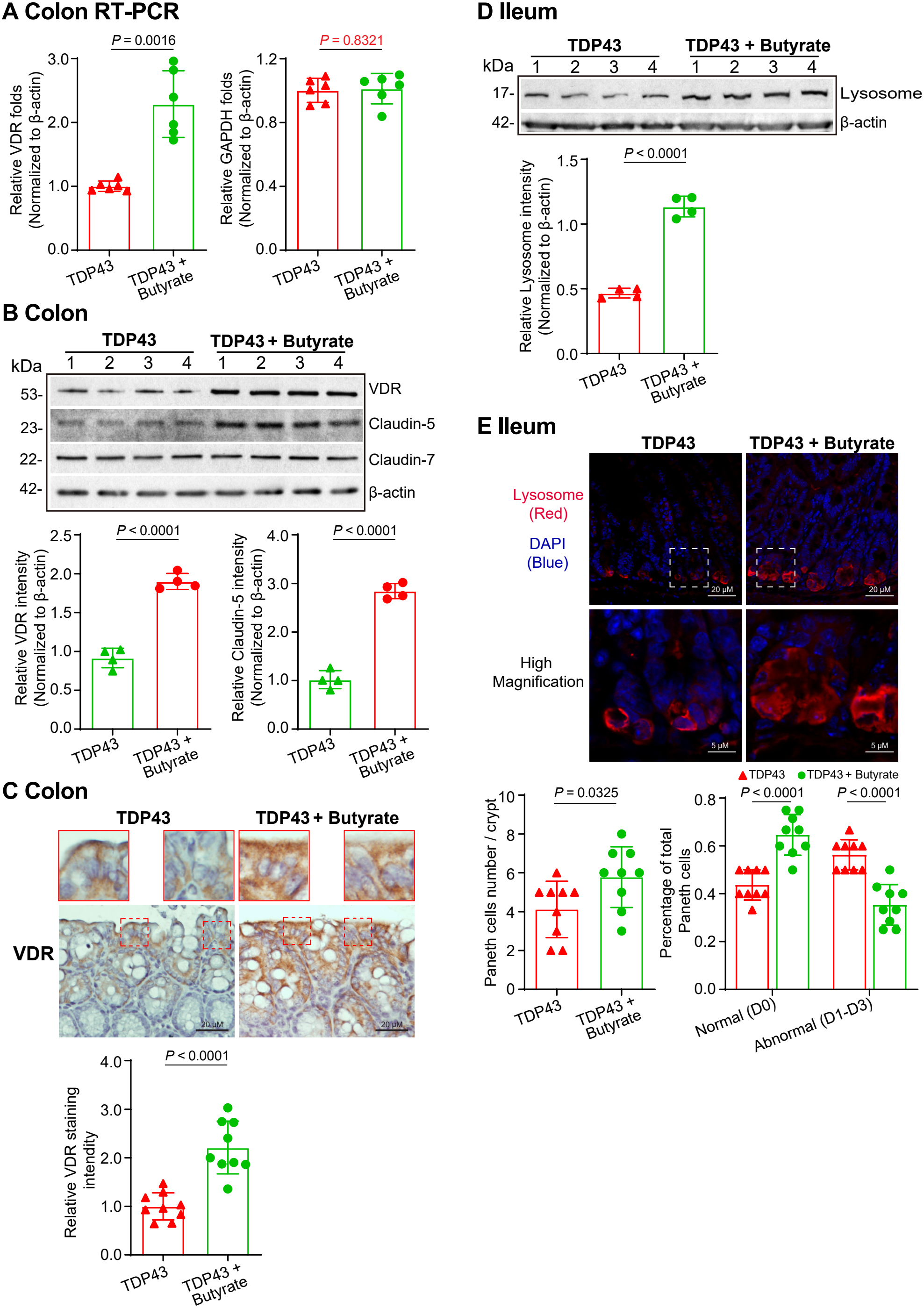
Butyrate treatment restored VDR in the intestine of TDP43 mice. **(A)** TDP43 mice with butyrate treatment had significantly increased VDR mRNA level compared with TDP43 mice without treatment via RT-PCR. TDP43 mice were treated with 2% butyrate in drinking water from the age of 9 to 12 weeks. Data are expressed as mean ± SD and statistically compared using Welch’s *t*-test with *P*-value indicated (n = 6). **(B)** TDP43 mice with butyrate treatment showed a significantly increased intestinal VDR and Claudin-5 expression, compared with TDP43 mice without treatment via WB. Data are expressed as mean ± SD and statistically compared using Welch’s *t*-test with *P*-value indicated (n = 4). **(C)** TDP43 mice treated with butyrate had increased VDR expression in intestines, as determined by IHC staining. Data are expressed as mean ± SD and statistically compared using Welch’s *t*-test with *P*-value indicated (n = 9). **(D)** In ileum, TDP43 mice with butyrate treatment significantly restored Lysosome compared with TDP43 mice without treatment via WB. Data are expressed as mean ± SD and compared statistically using Welch’s *t*-test with *P*-value indicated (n = 4). **(E)** TDP43 mice with butyrate treatment had significantly increased number of Paneth cells / crypt, compared with TDP43 mice without treatment via lysosome IF staining. Data are expressed as mean ± SD, n = 9 and statistically compared using Welch’s *t-*test with *P*-value indicated. TDP43 mice with butyrate treatment significantly increased the percentage of normal Paneth cells and decreased percentage of abnormal Paneth cells, compared with TDP43 mice without treatment. Data are expressed as mean ± SD and compared statistically using two-way ANOVA test with *P*-value indicated (n = 9).

### Enhanced VDR and related proteins in the intestine of TDP43 mice with probiotic treatment

TDP43 mice treated with probiotics (VSL#3 1 × 10^9^ CFU) daily by oral gavage delayed the ALS progression ^13^. We found that probiotic treatment significantly increased VDR mRNA level (**Figure 6A**). Probiotic treatment significantly increased protein expression levels of VDR and Claudin-5 (**Figure 6B**). Increased VDR in intestinal TDP43 mice with probiotics was observed in IHC staining (**Figure 6C**). Compared to TDP43 mice without treatment, TDP43 mice with probiotics significantly restored Lysosome (**Figure 6D**), increased number of Paneth cells / crypt, increased percentage of normal Paneth cells, and decreased percentage of abnormal Paneth (**Figure 6E**). Increased VDR level was correlated with increased rotarod time (**Fig. 6F)**, indicating stronger muscle function with higher VDR level.

**Figure 6.**
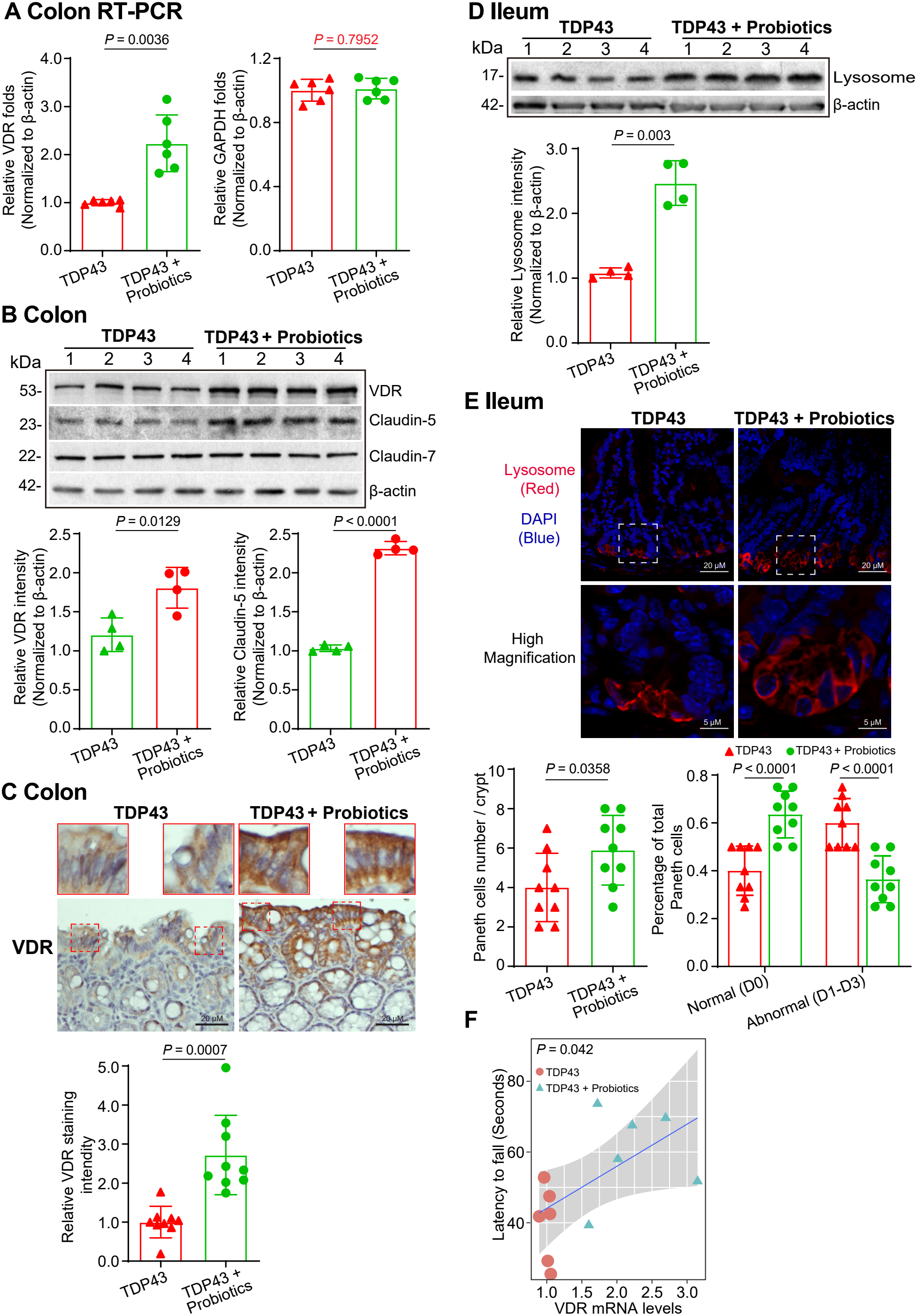
Probiotics treatment led to enhanced VDR and related proteins in the intestine of TDP43 mice. **(A)** In colon, TDP43 mice with probiotics treatment had significantly increased VDR mRNA level compared with TDP43 mice. TDP43 mice were treated with probiotic VSL#3 daily by oral gavage from 9 to 12 weeks. Data are expressed as mean ± SD and statistically compared using Welch’s *t*-test with *P*-value indicated (n = 6). **(B)** TDP43 mice with probiotic treatment showed a significantly increased intestinal VDR and Claudin-5 at the protein levels by WB. Data are expressed as mean ± SD, n = 4 and statistically compared using Welch’s *t*-test with *P*-value indicated. **(C)** Increased VDR expression in TDP43 mice with probiotics treatment. The relative IHC staining intensity was quantified using ImageJ with counting three images for each sample. Data are expressed as mean ± SD, n = 9; using Welch’s *t*-test with *P*-value indicated. **(D)** TDP43 mice with probiotics significantly restored Lysosome expression compared with TDP43 mice without treatment via WB. Data are expressed as mean ± SD and compared statistically using Welch’s *t*-test with *P*-value indicated (n = 4). **(E)** TDP43 mice with probiotic treatment significantly increased the number of Paneth cells / crypt via lysosome IF staining. Data are expressed as mean ± SD, n = 9 and statistically compared using Welch’s *t-*test with *P*-value indicated. Probiotics treatment significantly increased the percentage of normal Paneth cells and decreased the percentage of abnormal Paneth cells. Data are expressed as mean ± SD and compared statistically using two-way ANOVA test with *P*-value indicated (n = 9). **(F)** VDR level was positively correlated rotarod time in TDP43 mice treated with probiotics. A regression analysis of VDR mRNA expression levels against rotarod time was performed, and a scatter plot was generated with a regression line. The *P*-value in the plot indicates the significance level of Spearman correlation coefficient. n = 6 and the statistical analyses and scatter plot were performed using R software.

## Discussion

In the current study, we explored the contribution of intestinal VDR to slow down the ALS progression. We used two ALS models, SOD1^G93A^ and TDP43 mice, to investigate intestinal VDR expression during ALS progression and found reduction of VDR before onset and at the early stage of ALS. At the molecular level, VDR target gene *Claudin-5* and downstream readout lysosome were also reduced during the ALS progression. We then treated mice with sodium butyrate or probiotics, known for their therapeutic roles in intestinal dysbiosis. Enhancing intestinal VDR is corelated with stronger muscle function and slower ALS progression.

Low levels of vitamin D are common in ALS patients and have been associated with greater ALS severity ^17–19^. Although supplementation is generally recommended in vitamin D-deficient ALS patients as well as in other populations of neurodegenerative diseases in order to prevent medical complications, vitamin D supplementation studies in ALS have shown conflicting results on survival, and vitamin D has not proven to be a disease-modifying therapy for ALS. Trojsi et al showed that a 6-month supplementation of vitamin D in ALS patients had no significant effects on motor dysfunction ^39^, while Karam et al reported a slower decline of ALSFRS-R after 9 months of supplementation ^40^ The proposed effects of vitamin D on the pathophysiology of ALS include reduction of oxidative stress and inflammation, reduction of hypoxic brain injury and the effect of glutamate insult ^41^. The role of the vitamin D/VDR system in these proposed mechanisms is not clear, as there is no clinical research looking at vitamin D supplement and VDR level in patients with ALS.

It has been generally considered that low vitamin D is a *consequence* of poor overall health, limited mobility, dietary issue, and decreased sun exposure in patients with ALS. However, the role of VDR or microbiome has not been considered. Our study demonstrates a reduced level of VDR in intestines of SOD1^G93A^ and TDP43 mice, and treatment with butyrate and probiotics increased VDR expression. It remains to be seen whether these findings will be duplicated in human studies; furthermore, whether the level of human intestinal VDR expression can be a marker of ALS disease progression or response to treatment.

The limit of our current work is that we only study the changs of VDR in the ALS animal models. Medical consensus still firmly recommends routine screening and standard supplementation of vitamin D. This is necessary to preserve bone health, maintain calcium absorption, and prevent the secondary medical complications associated with profound deficiency ^39^. However, we do not have direct data of probiotic use and their impacts on VDR level in the ALS patients. It is known that intestinal inflammation and microbiome contribute to human ALS ^42^. To move forward, we need answer these questions whether change in the microbiome environment leads to changes in VDR expression and clinical status.

In summary, we have demonstrated a novel link between intestinal VDR expression and ALS progression using two mouse models. Reduced intestinal VDR expression was observed before the onset of ALS and further reduction was observed while the ALS progresses. Bacterial metabolites and beneficial bacteria were able to enhance VDR and its downstream targets, e.g., tight junctions and host defense for healthy microbiome, thus slowing down the disease progress. Our study provides a potential therapeutic strategy by targeting VDR expression with metabolites or beneficial microbes to treat ALS through a gut-microbiome-neuron axis.

## Materials and Methods

### Animal models

We used SOD1^G93A^ (B6SJL-Tg (SOD1-G93A) 1Gur/J, stock No. 002726) and age matched wild type mice from Jackson Laboratory. TDP43 (B6.Cg-Tg(Prnp-TARDBP*A315T)95Balo/J, stock No.010700) and WT mice (C57BL6/J, strain #: 000664) were also from Jackson Laboratory. All experiments were carried out in strict accordance with the recommendation in the Guide for the Care and Use of Laboratory Animals of the National Institutes of Health. The protocols were approved by the IACUC of Jesse Brown VA Medical Center Committee on Animal Resources (VA 23-01 and VA 24-16) and University of Illinois Chicago Committee on Animal Resources (ACC 23-149 and ACC 24-203).

### Butyrate treatment in ALS mouse models

SOD1^G93A^ or TDP43 and age matched WT mice respectively, were divided into groups randomly, as descripted in our previous studies ^11, 13, 14^. Briefly, sodium butyrate (Sigma-Aldrich, 303410) was given at a 2% concentration in filtered drinking water. Control group receives filtered drinking water without sodium butyrate ^11, 13, 14^. All animals are weighted and received detailed clinical examination, which included appearance, movement and behavior patterns, skin and hair conditions, eyes and mucous membranes, respiration and excreta. The SOD1^G93A^ mice (16-week-old) were sacrificed by the end of the 7-week butyrate treatment. The TDP43 mice (12-week-old) were sacrificed.

### Probiotic treatment in TDP43 mice

Age-matched TDP43 mice were divided into groups randomly. Mice were daily gavaged with probiotics VSL#3 (VSL Probiotics, VSL#3) 1X10^9^ CFU in 0.1 ml of HBSS or an equal volume of HBSS starting at 9 weeks of age ^13^. The 12-week-old mice were sacrificed.

### Western blot analysis and antibodies

Mouse intestinal mucosal cells were collected by scraping from mouse colon, including proximal and distal colon, as previously described ^43–45^. Primary antibodies are: anti-VDR (Santa Cruz Biotechnology, SC-13133), anti-Claudin-5 (Invitrogen, 35-2500), anti-Claudin-7 (Invitrogen, 34-9100), anti-Lysosome (Cell signaling, 60487) or anti-β-actin (Sigma-Aldrich, A1978) antibodies. Membranes probed with more than one antibody were stripped before re-probing. Western blot bands were quantified using Image Lab 4.01 (Bio-Rad).

### Immunohistochemistry

Immunohistochemistry staining was performed by following previously described protocol^26, 43, 46^. The anti-VDR primary antibody (Santa Cruz Biotechnology, SC-13133) was incubated overnight at 4°C. Next day, sections were incubated with secondary antibody (1:100; Jackson Immune Research, 115-065-174), VECTASTAIN ABC reagent (Vector Laboratories, PK-6100), and peroxidase substrate (Vector Laboratories, SK-4800), followed by hematoxylin counterstaining (Leica, 3801570) and Permount mounting (Fisher Scientific, SP15-100). Quantification of staining intensity was performed using ImageJ.

### Immunofluorescence

Formalin-fixed, paraffin-embedded intestinal and lumbar spine sections (5 μm) were used for immunofluorescence staining, as previously described ^21, 35^. Primary antibody anti-Lysosome antibody (Cell Signaling Technology, 60487) was incubated overnight at 4°C, followed by 1 h-Alexa Fluor 594-conjugated secondary antibody (Invitrogen, A-11012) incubation at room temperature next day and DAPI (Life Technologies, D1306) and mounting with SlowFade (Life Technologies, S2828). Images were acquired using a Zeiss LSM 980 confocal microscope with Airyscan. ImageJ was used for quantification of fluorescence.

### Real-Time Quantitative PCR

Total RNA was extracted from mouse colonic epithelial cells by using TRIzol (Fisher Scientific, 15596026, Waltham, MA, USA) and using the iScript cDNA synthesis kit (Bio-Rad Laboratories, 1708891). qPCR was performed by using CFX96 system iTaqTM Universal SYBR green Supermix (Bio-Rad Laboratories, 1725121) according to the manufacturer’s instructions and previously published protocols^46, 47^. β-actin was used for gene expression normalization. Primer-BLAST tool or Primer Bank were used for primer design (**Table 1**) ^46^.

**Table 1:**
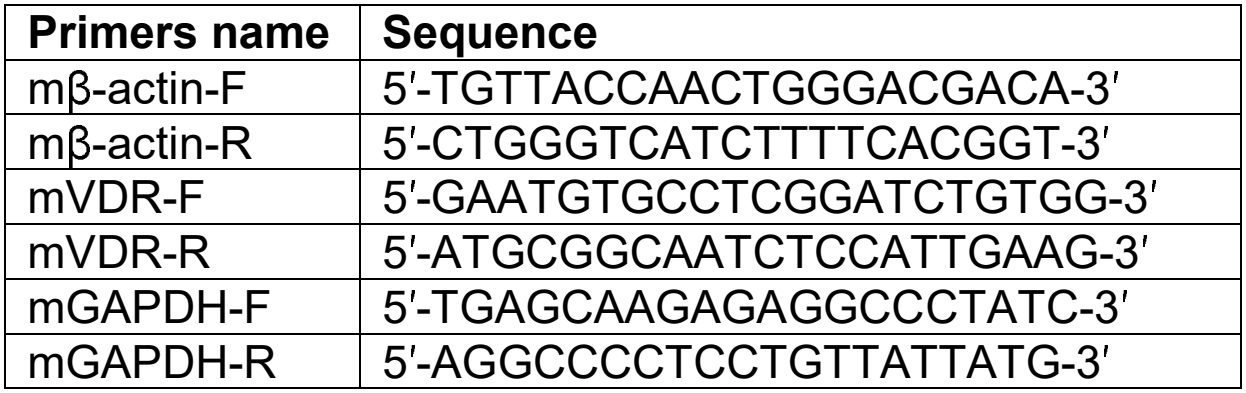
Real-time PCR primers.

### Statistical analysis

All data were expressed as the mean ± SD. All statistical tests were 2-sided. All *P*-values <0.05 were considered statistically significant. The goodness-of-fit tests for normality of the data were performed using Shapiro-Wilk test as we described in Xia and Jun (2026)^48^. Based on data distributions, the differences between samples were analyzed using Welch’s *t*-test for two groups and two-way ANOVA for more than two groups as appropriate, respectively. Spearman correlation analyses were conducted, as described in Xia and Sun (2024)^49^. We performed a regression analysis of VDR mRNA expression levels against rotarod time, generated a scatter plot with a regression line. All the correlation and regression analyses along with scatter plots were generated using the latest released R version 4.6.2 (October 29, 2026). Other statistical analyses were performed using GraphPad Prism 8 (GraphPad, Inc., San Diego, CA., USA).

## Acknowledgements/Funds

We would like to acknowledge the VA Merit Award 1 I01BX004824-06, VA Collaborative Merit Award 1I01BX006878-01A1, VA Research Career Scientist Award IK6RD002929-01, the NIDDK/National Institutes of Health grant R01 DK134343 and R01DK114126 to Jun Sun. Erykah Walton, MD/PhD student, is a NIH T32 fellow (T32AG057468). The study sponsors play no role in the study design, data collection, analysis, and interpretation of data. The contents do not represent the views of the United States Department of Veterans Affairs or the United States Government.

The iThenticate was used to check similarity by the Comprehensive Physiology editorial office.

## Conflict of interest

The authors declare no conflict of interest.

## Notes

### Competing Interest Statement

The authors have declared no competing interest.

